# Tomo4D: depth-resolved 4D-STEM by tomographic reconstruction

**DOI:** 10.64898/2026.12.11.769961

**Authors:** Shai Kiriati, Jose-Jesus Fernandez, Michael Elbaum

## Abstract

4D-STEM in the scanning nanoprobe mode records an electron diffraction pattern at each position of a 2D real-space scan. Tomography combines projected images of a particular parameter, typically absorption or scattering, from multiple view angles in order to reconstruct a volume representation in three dimensions. In this paper we present tomo4D-STEM for reconstructing the pattern of 2D diffracted intensities from any voxel in the 3D volume. This task entails a massive parallelization to enable the reconstruction in reasonable time. The resulting 5D hypercube offers versatile interpretations including application of virtual detector masks, depth-resolved Bragg scattering for material identification, and differential scattering cross-sections for composition-dependent segmentation. A tilt series of projections may also be extracted from local regions of interest identified by the diffraction. We apply the data processing method to cryo-tomography of thick biological specimens, T4 bacteriophage and tissue culture cells, where the raw projections are uninformative due to overlap of multiple features. The approach represents an extension of the capabilities of cryo-tomography based on conventional phase-contrast TEM.

## Introduction

Electron tomography is the primary tool for investigation of cell ultrastructure at nanometer resolution. The combination with cryogenic sample preparation provides a view of the native, fully hydrated state, unaltered by chemical cross-linkers or heavy metal stains. Combined further with sub-tomogram averaging, sub-nanometer resolution can be achieved for particular macromolecular complexes (Schur 2019; Turoňová et al. 2020). Conventional cryo-ET suffers two important shortcomings, however. The first is optical: the defocus spread induced by electron energy loss in the specimen and the consequent need for an energy filter limits the accessible specimen thickness to a few hundred nanometers (Rez et al. 2025). The second is conceptual: structural features are recognized by morphology, whether membrane-bound organelles, cytoskeletal filaments, or molecular machines such as ribosomes or nuclear pore complexes. This is in contrast to fluorescence microscopy, which reports specifically on chemical composition by visual display (Wang et al. 2024). Combining the two in a correlative fashion is not trivial because of the large gap in resolution (Kirchweger et al. 2023; Pierson, Yang, and Wright 2024). In addition, the spectral range of fluorescent reporters is not large. In principle, electron microanalytic techniques such as electron energy loss spectroscopy (EELS) or energy dispersive X-ray spectroscopy (EDX) can identify elements (Wolf et al. 2017; Pfeil-Gardiner et al. 2024; Seifer, Houben, and Elbaum 2024), but the signals are weak and in general it is challenging to combine them with low-dose tomography of sensitive biological specimens.

Electron diffraction provides a complementary route to material characterization and structural analysis. Indeed, the scanning TEM (STEM) modality is based on integration of electron scattering over distinct angular domains of the diffraction plane. Inclusion of the forward direction, for example, produces a bright field (BF) image, while its exclusion defines the dark field (DF). Cryo-STEM tomography (cryo-STET) circumvents the defocus spread problem and is able to access thicker volumes than conventional cryo-ET (Wolf, Houben, and Elbaum 2014). Alternatively, 3D electron diffraction (3DED)/MicroED (Gemmi et al. 2019,Jones et al. 2018)) records the diffraction during a tilt series acquisition similarly to X-ray crystallography. This provides structural characterization of crystalline materials by their Bragg scattering. However, this method relies on locating the object of interest so that it alone is in the illuminated path over all tilts. Essentially, diffraction provides no spatial resolution.

4D-STEM methods enable nanoprobe diffraction, recording diffraction patterns locally under the illuminated probe (Ophus 2019). A suitable choice of convergence and detection angles enable investigation of crystalline domains, including isomorphs, grain boundaries, strain fields, etc, or amorphous materials via analysis of atomic radial distributions from the scattering patterns (Liu et al. 2026). These methods can be combined conveniently with high angle annular dark field (HAADF) imaging as shown in the scheme in Fig 1. Alternatively, forward scattering carries phase information in the bright field. While there is an inevitable trade-off between spatial and diffraction resolution, the bright field phase may be exploited either simultaneously or sequentially by methods based on differential phase contrast (DPC) (Lazić, Bosch, and Lazar 2016), tilt corrected bright field (tcBF) (Yu et al. 2025), shadow montage (Seifer, Houben, and Elbaum 2026), or ptychography (Pei et al. 2023; Küçükoğlu et al. 2024). However, due to limited applicability of the kinematic theory of diffraction, which is especially relevant for thick samples, a quantitative analysis of diffraction patterns from isolated crystals is associated with substantial modeling effort (Cowley and Moodie 1957; Bethe 1928). This becomes even more complex if the sample in the beam consists of multiple crystals or a structurally inhomogeneous volume.

**Figure 1.**
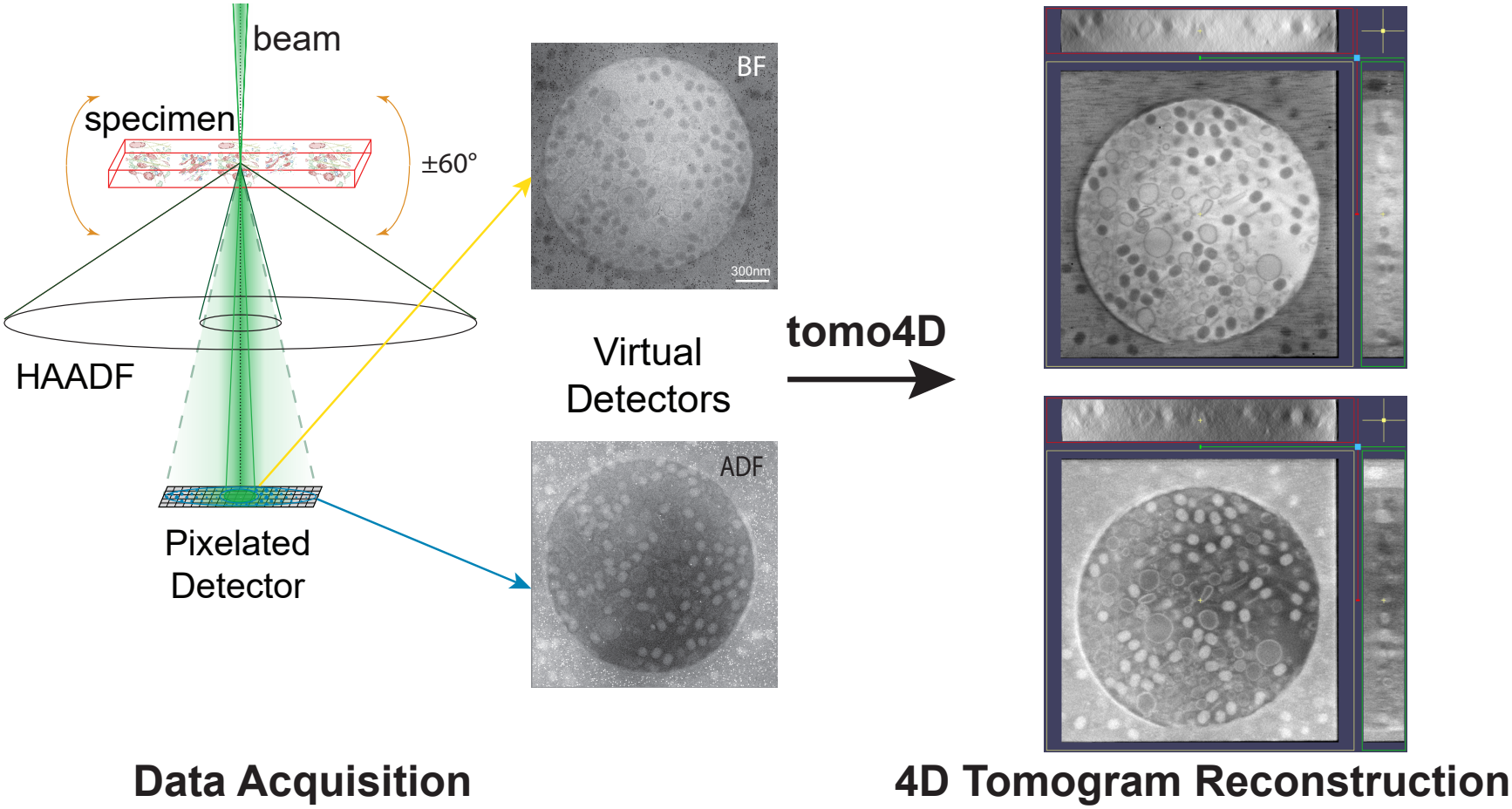
Tomo4D measurements and results. A schematic view of tomographic 4D-STEM measurement setup (left) with sample projection images from virtual detectors in the bright field (BF) or annular dark field (ADF) (middle). After recording and aligning a tilt series, we reconstruct a tomogram from the entire 4D-STEM dataset as a five dimensional hypercube (*z, y, x, k*_*y*_, *k*_*x*_). Virtual detectors may then be applied as masks to the reconstructed diffraction space (*k*_*y*_, *k*_*x*_) of each 2D slice to produce images from the 3D volume (right).

For real-space imaging, depth resolution is provided by tomography. A volume map is reconstructed by combining projection information viewed from multiple angles. Tomographic reconstruction typically involves a single scalar value such as the linear absorption coefficient in medical X-ray imaging. Conventional STEM contrast is based on integration over specific angle ranges in the diffraction plane, for example a disk detector recording the forward scattering to a bright field image and an annular dark field detector recording some complementary scattering range to form a dark field image. With suitable electronics, both signals may be recorded simultaneously; comparing the correlated reconstructions may then provide complementary information. As a motivating example we show in Supplementary Fig **S1** an analysis from an archival dataset of a cell with a prominently centered mitochondrion containing calcium phosphate matrix granules and lipid droplets in the same field of view (Wolf et al. 2017). The difference in scattering between different materials in different regions allows material-based segmentation, as shown in Supplementary Fig **S1** and Movie 1.

Our present goal is to reconstruct the full diffraction plane per voxel in real space, so as to achieve a reconstruction of diffracted intensities resolved in three dimensions. Virtual detectors may then be applied to the reconstructed hyper-volume, rather than the projection data.Alternatively, 3D real-space masks may be applied to the hyper-volume to resolve the diffraction of a specific object, or even to segment a volume according to measures from the diffraction space. This is a formidable task in terms of image processing. Even for a relatively small diffraction sampling of 100×100 pixels, the full hyper-volume is equivalent to 10,000 individual 3D reconstructions. To this end we have developed an efficient software tool, tomo4D, to generate such reconstructions in a highly optimized manner, and we demonstrate several analyses enabled by the new capability.

## Methods

### Specimen Preparation

T4 bacteriophage were grown in E. coli cells as previously described (Seifer et al. 2024). After reaching the desired E. coli cell concentration (OD_600_ 0.3 − 0.4), we incubated with 10^10^ phages for 5 hours at 100 rpm. The suspension was centrifuged (5000g for 30 minutes) to break the remaining cells, and filtered at 0.46*µm* and then 0.22*µm* pore size. The filtrate was centrifuged again (35,000g for 40 minutes) to pellet the phage, and remaining debris was extracted from the supernatant. Finally, the pellet was resuspended in Tris buffer and stored at 4 °C. Phage specimens were applied to standard copper EM grids (Quantifoil Micro Tools Gmbh) with holey carbon film R1.2/1.3, together with 10 nm diameter gold nanoparticles and plunged to liquid ethane using the Leica EM-GP, then stored in liquid nitrogen until use.

Cells of the U2-OS cell line were cultured directly on gold grids with holey carbon film R2/2 (Quantifoil). 10 nm gold nanoparticles were added as fiducial markers to assist in tomographic alignment, or, alternatively, CdSe/ZnS semiconductor nanoparticles were added to the cells with incubation for 3 hours before one-sided blotting and plunging to liquid ethane, also using the Leica EM-GP.

### Tomographic 4D-STEM Acquisition

4D-STEM tomograms were recorded as described in an earlier publication from our lab (Seifer, Houben, and Elbaum 2026), using a pixelated hybrid detector (ARINA, DECTRIS SA) on a Tecnai T20-F S/TEM microscope (FEI, Inc) operating under control of SerialEM (O’Toole et al. 2018). Data for Figs 6 was recorded on a Titan Krios (Thermo Fisher Scientific, Inc) microscope equipped with a similar camera and an updated custom SavvyScan scan generator (Seifer and Elbaum 2026). Both microscopes operated in STEM microprobe mode (200 or 300 kV, respectively) with a semi-convergence angle of 0.8 mrad, making 41 tilts at 3° intervals over a range of ±60° in the “dose-symmetric” mode (Hagen, Wan, and Briggs 2017). 4D-STEM images of 1024×1024 real-space pixels were recorded with the diffraction plane recording at 2× binned 96×96 pixels. Individual 4D-STEM images of the tilt-series are therefore (1024, 1024, 96, 96) in size, approximately 20 GB, and are stored in compressed HDF5 format using the original 16-bit integer data type from the detector.

Beyond the earlier reported protocol, two 4D-STEM scans with different camera lengths, i.e., projector lens magnifications, were recorded at each mechanical stage tilt; these covered a range up to 5 and 50 mrad on the pixelated detector face. With suitable defocus, the former may be used to produce a phase contrast image with higher spatial resolution, whereas the latter provides a substantial range of the dark field that covers both short range order and atomic scattering.

### Tomo4D-STEM Reconstruction

Tomographic reconstruction from the acquired 4D tilt series is accomplished by following these essential three steps:

1. Determination of the tilt-series alignment parameters.
2. Alignment of the 4D tilt-series. This can include shifting of the diffraction plane to account for descan and to center the diffraction pattern.
3. Reconstruction of a 5D tomogram (3D real space + 2D diffraction space) from the aligned 4D tilt-series.

### Determination of the Alignment Parameters

The images of the acquired 4D tilt series are first processed to virtual images by integrating the bright or dark field signals, or by more involved methods such as shadow montage (Seifer, Houben, and Elbaum 2026). Next, the set of virtual images are used to find the optimal alignment parameters with standard tilt-series alignment programs. We utilize the fiducial-based procedure in IMOD (Kremer, Mastronarde, and McIntosh 1996) to obtain the alignment parameters and refined tilt angles (extracted as .xf file representing affine transform for each projection and .tlt file representing refined tilt angles, respectively).

### De-Shifting and Alignment of the 4D tilt-series

In this stage, each individual 4D-STEM projection image in the tilt-series is loaded and processed separately as described. First, the descan parameters are calculated as explained in Fig 2 and then used to de-shift and center the diffraction pattern at each scan location.

**Figure 2.**
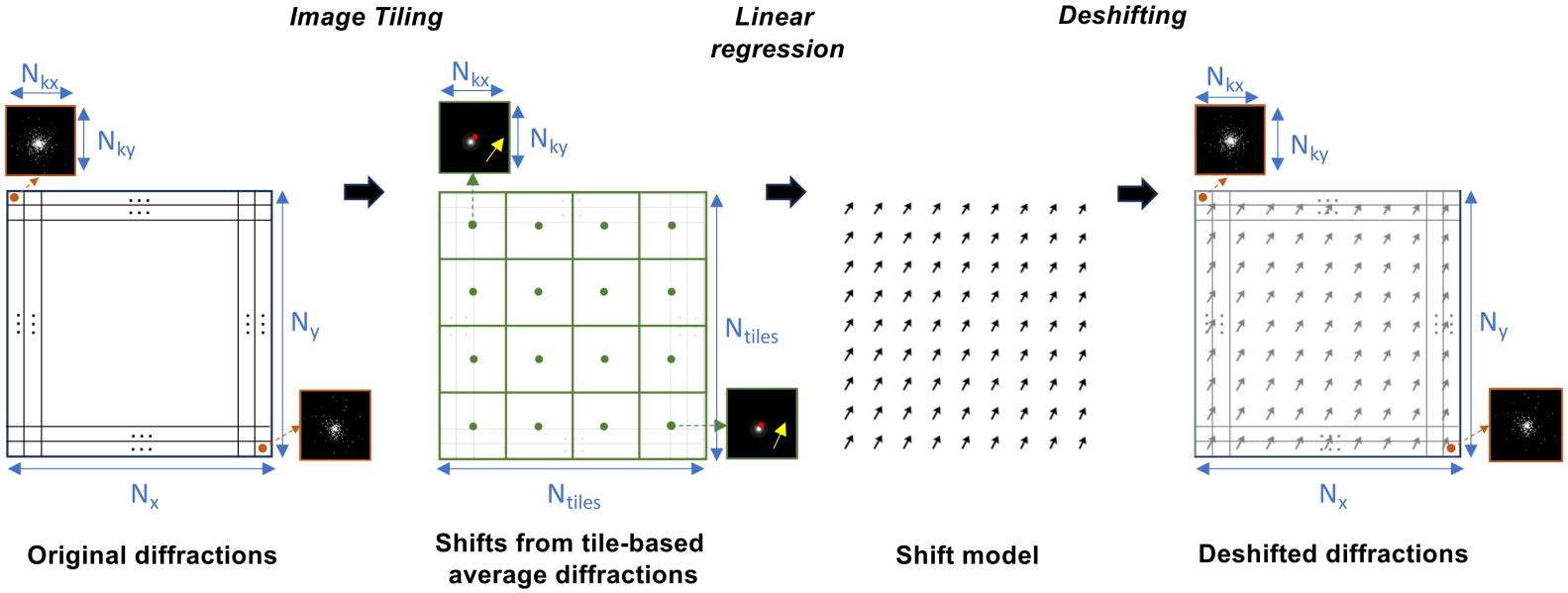
Procedure for diffraction deshifting. The original images containing off-centered diffractions are divided into tiles. Averaged diffractions are computed for each tile, and shifts (yellow arrows) are determined based on the locations of their center of mass with respect to the center of the diffraction plane (red dot). From the shifts determined at the tile positions (green dots), a linear regression model is computed that allows estimation of the spatially-variant shifts at any real-space position of the original image. Finally, the deshifting consists in using the estimated shifts to center the original diffraction patterns.

Next, the alignment parameters (which actually represent an affine transform) associated to the projection image are extracted from IMOD’s .xf file and are used to transform the real-space for all diffraction pixels. Here we devised a strategy for batching in diffraction space to take advantage of the GPU implementation of affine transform in cupy/scipy (Okuta et al. 2017; Virtanen, Gommers, Oliphant, et al. 2020). The aligned 4D images are saved in HDF5 format, using 16-bit floating point numbers rather than the original integer data type in order not to lose information due to interpolation and rounding. The aligned images comply with the convention that the tilt axis runs along the Y axis.

### Tomogram Reconstruction

The single-tilt axis geometry allows decomposition of the global tomographic reconstruction problem into a set of independent reconstruction subproblems corresponding to the planes perpendicular to the tilt axis (Agulleiro and Fernandez 2010). Therefore, our approach to the 4D-STEM tomogram reconstruction consists in reconstructing each such 4D plane (*z, x, k*_*y*_, *k*_*x*_) perpendicular to the tilt axis (i.e. Y axis).

The procedure in tomo4D is detailed in Fig 3. For a given 4D plane with index *y*, the corresponding projection data are read from the images of the aligned 4D tilt-series and assembled into a 4D array (*i*_*θ*_, *x, k*_*y*_, *k*_*x*_). These data, along with the tilt angles from IMOD’s .tlt file, are sent to the GPU, where the reconstruction takes place. The procedure processes the *N*_*ky*_ × *N*_*kx*_ diffraction pixels independently, thus treating the input data as a set of *N*_*ky*_ × *N*_*kx*_ projection data with size *N*_*tilts*_ × *N*_*x*_ to yield a tomogram with the same set *N*_*ky*_ × *N*_*kx*_ of reconstructed 2D planes with size *N*_*z*_ × *N*_*x*_. All voxels of all 2D planes are reconstructed simultaneously on the GPU. The resulting tomogram actually constitutes the reconstructed 4D plane (*z, x, k*_*y*_, *k*_*x*_). We note that the reconstructed (*k*_*y*_, *k*_*x*_) are not a simple plane in the 3D reciprocal space. For each tilt angle, what is projected to the (*k*_*y*_, *k*_*x*_) of the detector is a different plane through the reciprocal space. Projecting all of these planes onto the same coordinates, we end up with the (*k*_*y*_, *k*_*x*_) of the reconstruction, which unlike the coordinates of the raw data, represent a more complex 2D surface in the 3D reciprocal space. Since the (*k*_*y*_, *k*_*x*_) of the raw data come from planes rotated with respect to each other in angle *θ*, the planes can easily be re-parametrized in cylindrical coordinates (*k*_*y*_, *k*_*r*_, *θ*) (assuming *k*_*y*_ is the rotation axis). In this cylindrical coordinate frame, we essentially project to a shell (*k*_*y*_, *k*_*r*_) along the *θ* coordinate, up to our limited sampling in *θ*. This is illustrated in Supplementary Movie 2. We use the multiplicative SIRT (Simultaneous Iterative Reconstruction Technique)(Gilbert 1972) as the underlying tomographic reconstruction method since it inherently deals with non-negative data. Multiplicative SIRT iteratively refines the reconstruction according to the ratio experimental projections: calculated projections from the current iteration. This allows us to avoid negative numbers - which are not physically meaningful as intensities - without imposing a hard limitation that disrupts the optimization, like imposing non-negativity on additive SIRT. It also proved less sensitive to noise artifacts for weak signals, an important factor for low-dose imaging where electron counts the diffraction plane may be sparse.

**Figure 3.**
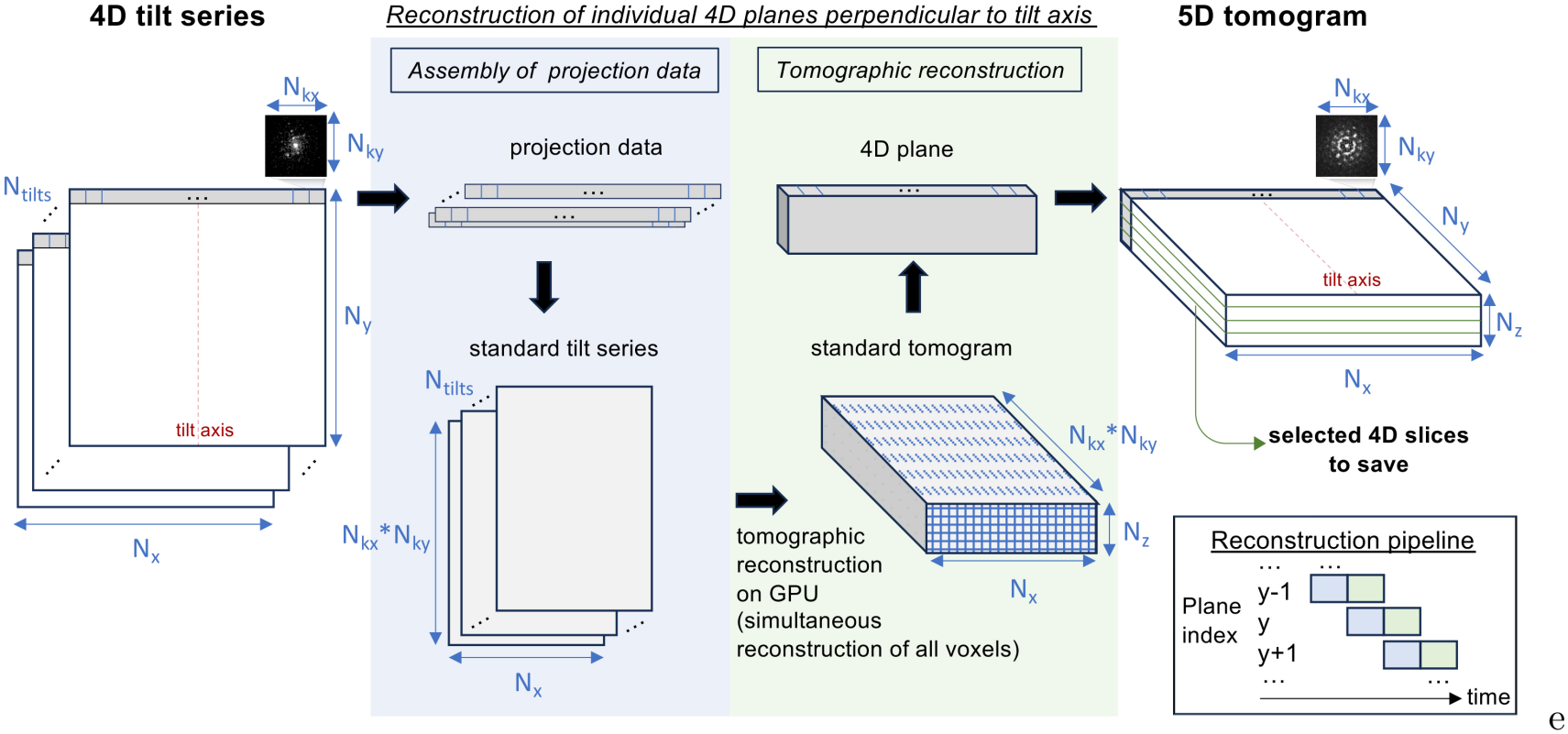
Procedure for 4D-STEM tomographic reconstruction in tomo4D. The output 5D tomogram is computed by reconstructing individual 4D planes perpendicular to the tilt axis running along the Y axis. The reconstruction of an individual 4D plane involves two steps. The first step (denoted by the box in cyan color) consists in the reading and assembly of the projection data corresponding to the 4D plane to reconstruct. These data (*N*_*tilts*_, *N*_*x*_, *N*_*ky*_, *N*_*kx*_) are read from the images of the input 4D tilt series (leftmost panel). They are then treated as a set of *N*_*kx*_ ∗ *N*_*ky*_ projection data with size *N*_*tilts*_ × *N*_*x*_, equivalent to a standard scalar 2D tilt series comprising *N*_*tilts*_ images of *N*_*x*_ ×(*N*_*kx*_ ∗ *N*_*ky*_). The second step (denoted by the box in green color) aims to perform the actual tomographic reconstruction on a GPU. On this device, all voxels are reconstructed simultaneously from their proper projection data, thereby yielding a set of *N*_*kx*_ ∗ *N*_*ky*_ reconstructed planes of size *N*_*z*_ × *N*_*x*_. Here we use 5 iterations of multiplicative SIRT as the tomographic method of choice. The resulting reconstruction actually corresponds to the reconstructed 4D plane (*N*_*z*_, *N*_*x*_, *N*_*ky*_, *N*_*kx*_) to be assembled in the 5D tomogram (rightmost panel). Because of the huge size of the 5D tomogram, only selected 4D slices (denoted by green lines) are saved. The inset (right bottom panel) shows our pipelining approach to overlapping the reconstruction of a 4D plane (green) with the assembly of the projection data (cyan) for the next plane to reconstruct, thereby hiding latency caused by the disk access.

Furthermore, to hide the significant latency associated with reading and assembling the projection data (*tilts, x, k*_*y*_, *k*_*x*_) required for every 4D plane to reconstruct, we implemented a pipelining approach to overlap computation and disk access (Fig 3, inset). Thus, while a 4D plane is being reconstructed, at the same time the projection data for the next 4D plane to reconstruct is read and assembled.

Due to the size of the data, we implemented saving individual *z* slices as 4D datasets, with the option to select which z indices to save. Our reconstructed data are written as arrays of (1024, 1024, 96, 96) in HDF5 format and using compression, with the final size of a single *z* slice being around 9 GB. We have also implemented an option to save smaller 5D subvolumes, cut to specific range of coordinates in (*x, y, z*).

## Results and Discussion

We demonstrate the new capabilities for depth-resolved diffraction reconstruction by tomo4D and present examples of its potential applications. These center on two common biological specimens of cryo-electron microscopy: bacteriophage (virus) and tissue culture cells. Gold nanoparticles have been added as fiducial markers to assist in tomogram alignment, and semiconductor quantum dots to simulate molecular labels used in fluorescence microscopy.

We demonstrate first the ability to reproduce the results of conventional STEM tomography. Fig 1 right side shows 3D views of the volume reconstructed by tomo4D, using virtual bright and dark field detectors applied *a posteriori*. Supplementary Fig **S2** compares slices of these reconstructions (panels (c) and (d)) to slices from tomograms reconstructed traditionally, with the virtual detectors applied to each raw projection (panels (a) and (b)). The 3D views of the tomo4D reconstructed tomograms appear separately in Supplementary Fig **S3**.

### Identification of crystalline materials by Bragg diffraction

We begin with analysis of the gold particles in the bacteriophage dataset. These appear dark in the BF and bright in the DF real-space representations, as expected. Upon inspecting the 4D-STEM reconstruction, the accumulated Bragg peaks sampled over the tilt series appear locally around each particle individually. The diffraction signal is confined axially to a thin virtual slice surrounding its appearance in the real-space volume. Reconstruction was implemented using SIRT rather than simple weighted back-projection, as described in the methods section.

Fig 4 demonstrates the analysis of a *single* gold nanoparticle. After alignment of the tilt series, projections through individual 2D pixels are easily cropped from the raw data. A number of representative tilts near zone axes of the crystal appear around a half circle in panel a, with the sum of all projections at the center. The series appears as Supplementary Movie 3. Obviously, the background signal originating from the rest of the thick specimen is large, and it would be impractical to extract intensities in the spirit of 3DED. Nonetheless, Bragg spots and spacings are clearly visible in the sum. Turning to the tomo4D reconstruction in panel b, it is clear that the diffraction spots appear sharply at the same plane where the BF image is reconstructed to highest contrast (z=0). Thus, the diffraction information is well resolved in depth. Moving up or down in steps of 8 pixels (twice the particle diameter of 4 pixels = 9 nm), contrast is lost in both the reconstructed real space and diffraction slices through the hypervolume. (See also Supplementary Movie 4.) With the particle in focus, the diffraction reconstruction shows Bragg spots clearly around rings corresponding to d-spacings for gold, indicated by fine circles in panel c. This opens the possibility to identify endogenous nanocrystals or to detect targeted labels within a larger tomogram. Alternatively, the crystal may be oriented by following strong unit cell diffraction from the originating location through the tilt series. By adding the diffraction from a number of such particles, the sum appears as a powder pattern representing the d-spacings (Fig **S5**).

**Figure 4.**
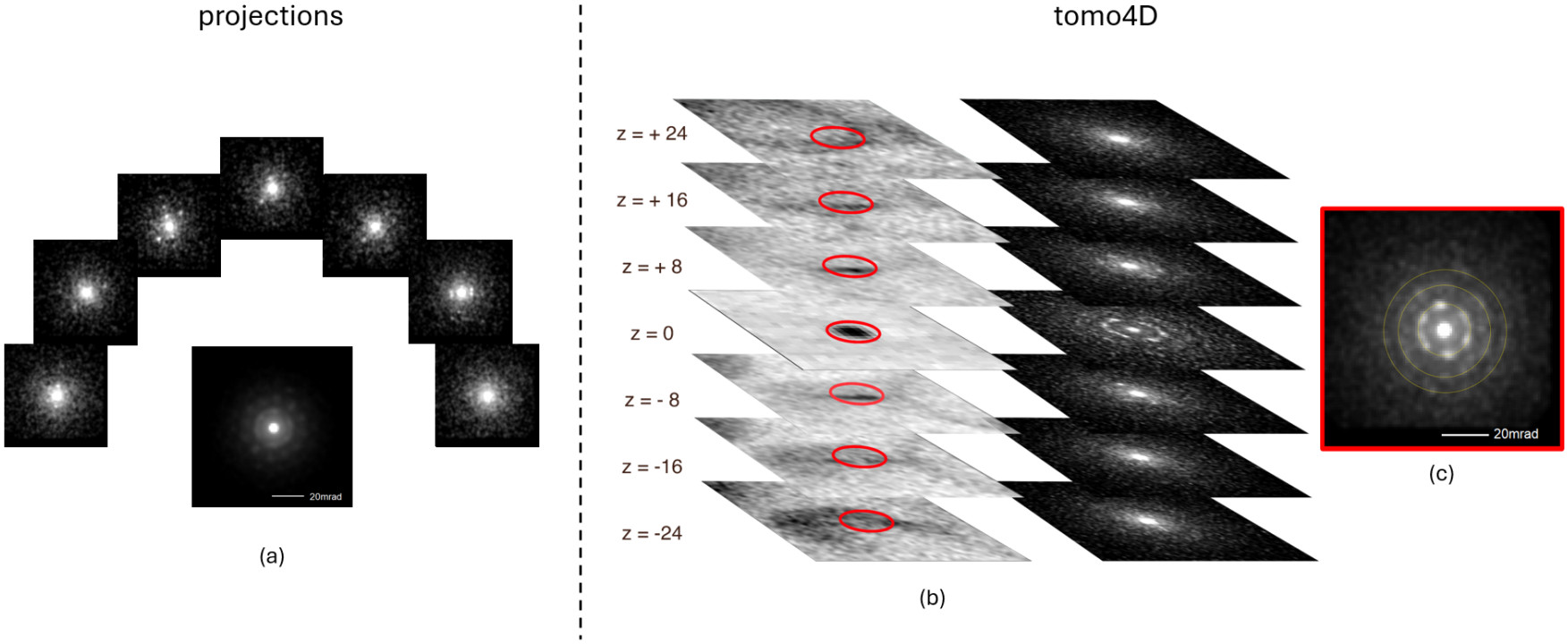
Demonstration of the diffraction reconstruction capabilities of tomo4D using gold nanoparticle. (a) Sample projection diffraction pattern acquired from the same particle at different tilts (small, top) and the sum of all tilts (large, bottom). (b) Demonstration of the depth-resolution abilities of tomo4D in the diffraction patterns, displaying data from different z planes in the reconstructed tomogram. On the left are the bright field images of the gold particle and the surrounding area, and on the right the diffraction extracted from the area covered by the gold particle when reconstructed in focus. (c) Reconstructed diffraction pattern of the gold in focus, with expected gold spacings marked in thin yellow rings. Diffraction images in panels (a) and (c) have been enhanced by gamma adjustment and bandpass filter for visibility, diffraction patterns in panel (b) went through gamma adjustment only.

In addition to the gold, we inspect a surface-bound particle (marked in Fig 5a) and easily confirm its identification as hexagonal ice (Fig 5b). The reconstructed diffraction is much sharper than that simply summed over all projections 5c, especially as the latter is largely hidden under the amorphous rings of vitreous ice that contribute throughout the sample volume. Nonetheless, several domains can be identified by apparent in-plane rotations of the diffraction at the same radii, as seen in Supplementary Movie 5.

**Figure 5.**
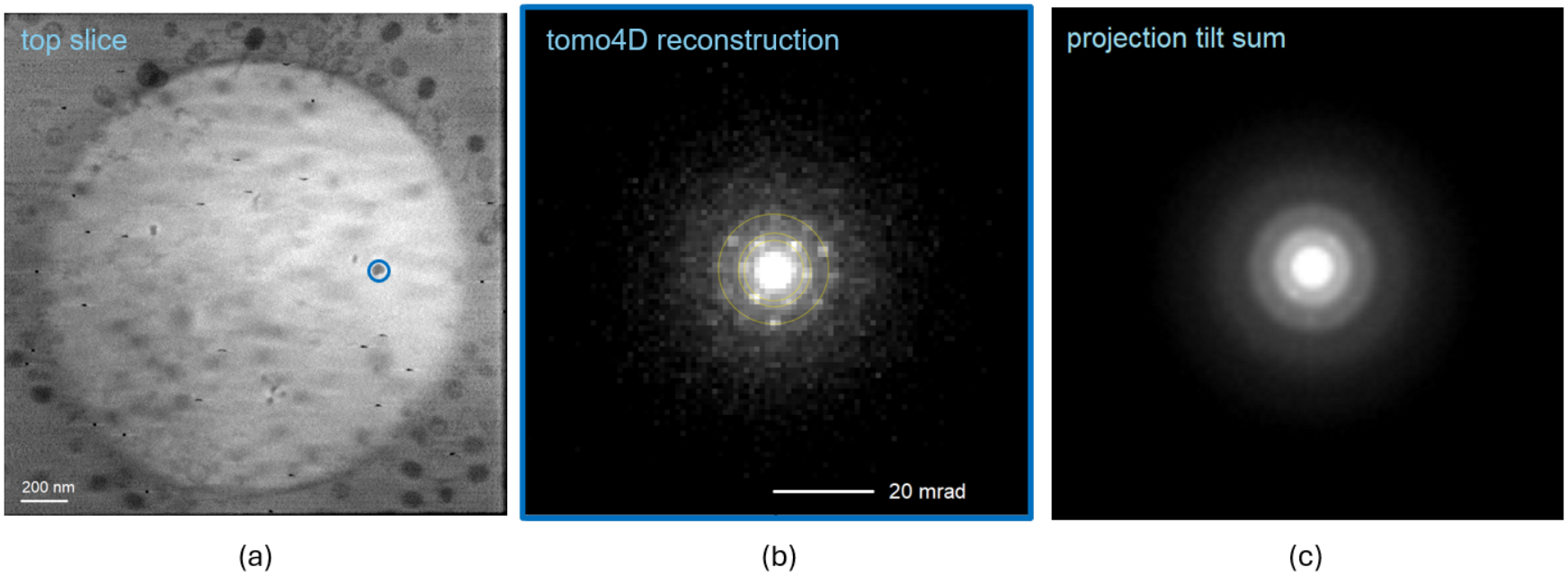
Surface contamination of polycrystalline ice. (a) BF from a reconstructed slice, with the ice crystal circled in blue. (b) Reconstructed diffraction from the ice crystal at the surface of the sample, whose real-space reconstruction appears in (a). Fine yellow circles indicate the scattering vector magnitudes characteristic of ice. (c) The diffraction summed over all projections of the ice crystal. Here the crystallinity is barely visible, unlike the reconstructions. Gamma correction was applied to (b) and (c)

An attractive application for the tomo4d tomographic diffraction analysis would be the use of nanoparticles as molecular labels. In order to test feasibility in applications for cell biology, we incubated a culture of cells grown directly on EM grids with CdSe/ZnS core-shell quantum dots (NN-Labs, 670-680 nm emission) that are often used as fluorescent labels in light microscopy. The particles appear primarily on top of the cells, but also underneath and occasionally within, after endocytosis. In the data collection we implemented a protocol of interleaved scan acquisitions. At each mechanical stage tilt in the tomographic series diffraction was acquired at two projector magnifications (camera lengths) to support both scattering and phase imaging, as described in the Methods section. For the latter we employed the shadow montage method of up-sampling (Seifer, Houben, and Elbaum 2026), with sample slices from the up-sampled tomogram displayed in 6a. Fig 6b shows a virtual section of the reconstruction in which small internalized particles are highlighted. By image contrast alone it would be difficult to identify them. The diffraction reconstruction, however, reveals Bragg peaks with d spacings characteristic of zinc blende CdSe structure (~1.8*Å*, ~ 1.1*Å*), Fig 6c,d. A virtual detector mask covering one of the diffraction rings is sufficient to segment the other visible nanoparticles; a second annular mask detects and segments ice crystals on the surface when combined with a lower intensity in the forward direction. Segmentations with colored labels (CdSe = red, ice = blue) appear in Supplementary Movie 6. Most intriguingly, the ice crystal detector also labeled some, but not all, of the ACP granules in the mitochondria. This led us to investigate more closely by summing the reconstructed diffraction from multiple (n≈400) ice-labeled voxels, after which a few Bragg spots and enhanced granularity indeed become visible at angles identifying crystalline ice. While we may only conjecture that they represent incipient nuclei or strongly-ordered water associated with the amorphous ACP, the observation does highlight the sensitivity of the analysis.

**Figure 6.**
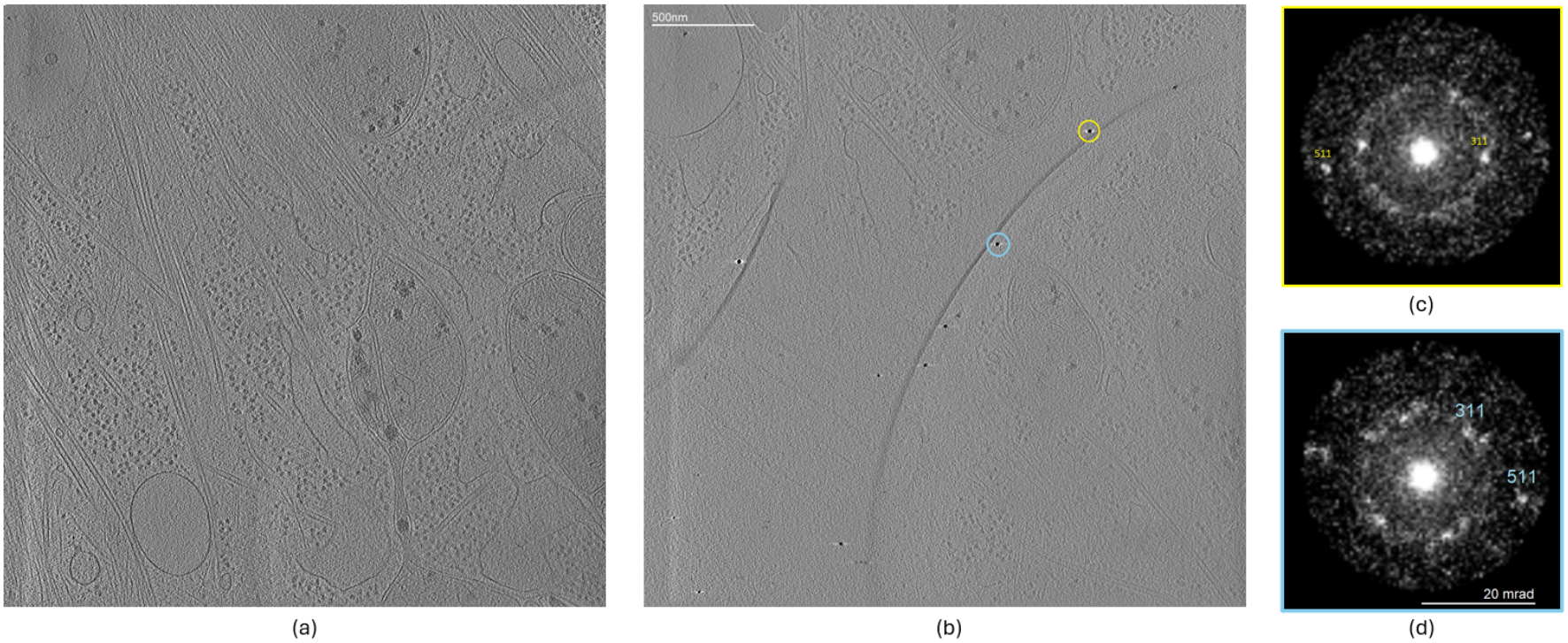
(a) Middle section from a shadow-montage reconstructed tomogram and diffraction from tomo4D reconstruction of cells with CdSe/ZnS quantum dots, showing cell content in high resolution. The large dark spots are calcium phosphate granules (b) BF slice showing a QDs (circled) inside the cell, near a mitochondrion. A few other QDs are visible. We chose two that are in-plane as examples. See also the color-labeled segmentation in Supplementary Movie 6. (c),(d) gamma-corrected reconstructed diffraction of the indicated QDs, with peaks marked for corresponding zinc-blende planes.

As a methodological stress test we also present the identification of a crystalline gold nanoparticle in a cell tomogram from a specimen that had become badly contaminated by “leopard ice” after many cycles into and out of the microscope, as seen in Fig 7. In a zoomed-in view, Fig 7c, a dark particle appears adjacent to a mitochondrion and calcium phosphate granule. Diffraction rings from the particle match the expected diffraction angles from gold, but the spots are not as clearly resolved as in other specimens. While the gold particle and the calcium phosphate granules appear similar in both BF and ADF images, their structure differs greatly; one is crystalline and the other amorphous. This information is reflected in the diffraction data. Inspired by fluctuation electron microscopy (Yi and Voyles 2012), we calculate the radial average and variance per distance from the forward beam in the reconstructed diffraction plane, and apply a simple clustering algorithm (KMeans, as implemented in PyTorch, Paszke et al. 2019) to distinguish the crystal from the amorphous granules, Fig 7d. The variance information from tomo4D-STEM reconstruction would not be available in a tomogram reconstructed from virtual detector annuli, and clustering with only the average diffraction per radius was unsuccessful.

**Figure 7.**
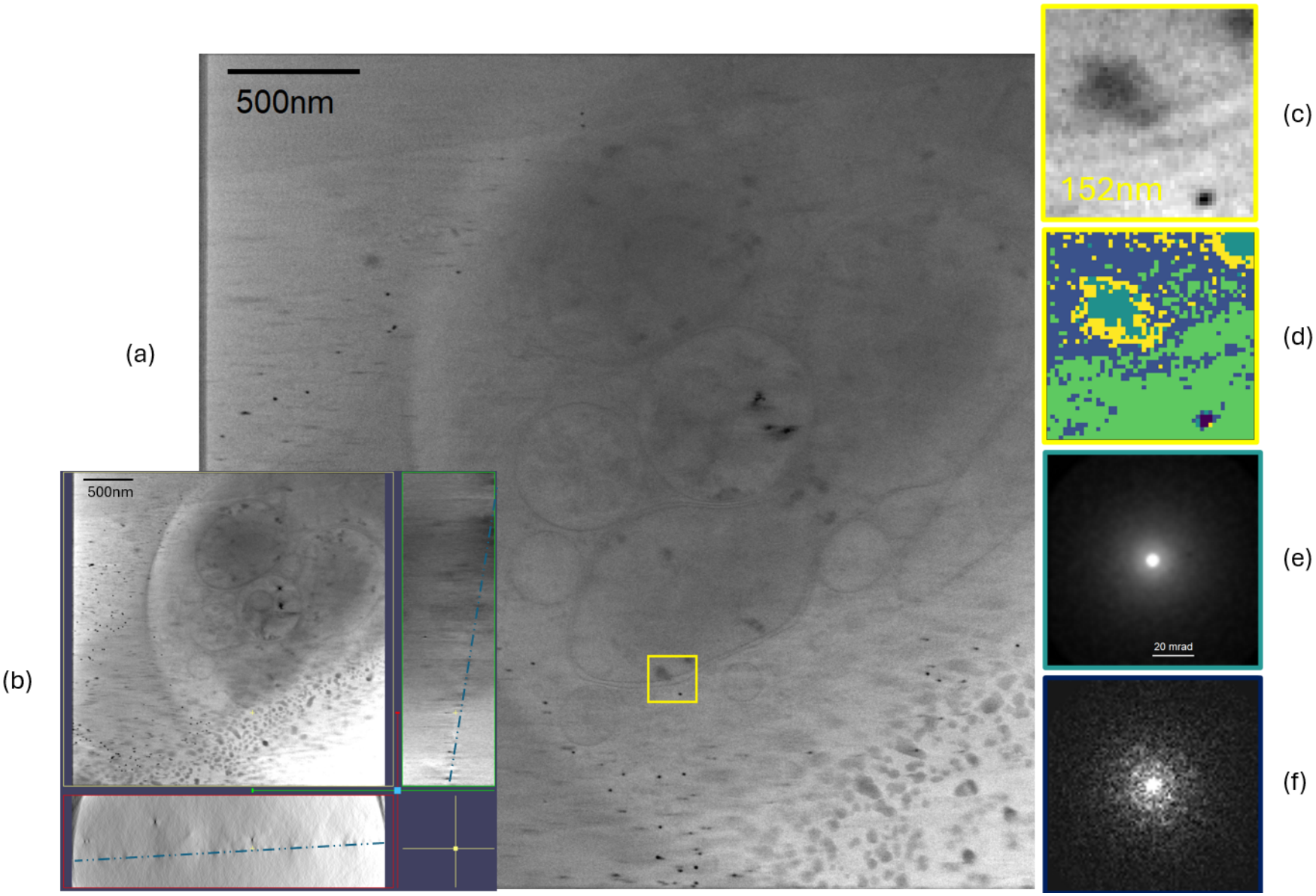
Tomo4D reconstruction of ice-contaminated cell with gold nanoparticles. (a) A virtual section through the interior of the cell. A mitochondrion and several membrane vesicles are visible. (b) A 3D view showing the surface layer of “leopard ice”. In the XZ and YZ views, the layer can be traced above the entire sample, as marked with the dashed line. (c) a zoom in of the yellow box in slice (a) showing the mitochondrion double membrane (middle) together with a gold nanoparticle (bottom right) and calcium phosphate granule (top right, top middle). (d) a KMeans classification of diffraction patterns per voxel in the same area by radial variance. The algorithm was allowed 5 classes; one of them (marked in dark blue) includes only the crystalline particle. (e) Tomo4D reconstructed diffraction of the calcium phosphate granules, averaged over the area segmented in teal (f) Tomo4D reconstructed diffraction pattern of the gold nanoparticle, segmented in dark blue. Gamma correction was applied to (e) and (f)

### Amorphous materials

The mitochondrial matrix granules offer another interesting material for analysis. Their composition was determined by analysis of X-ray emission (EDS), and their amorphous nature was deduced from the absence of noticeable blinking in the BF as the sample turns in the tilt series (Wolf et al. 2017). Conceivably, a similar consistency of intensity in the projections might be reached by clusters of disordered but nanocrystalline particles whose zone axes are uniformly distributed in solid angle. Such particles should nonetheless display sharp diffraction rings reflecting atomic spacings. In fact, as shown in Fig 7e and Supplementary Fig **S9**, no such sharp rings were observed. A previous study of synthetic ACP by X-ray powder diffraction found a very broad peak at scattering angle corresponding to a real-space distance of approximately 3 Å(Mahamid et al. 2010). Another in vitro study visualized the earlier conglomeration of so-called Posner’s clusters (Posner and Betts 1975) into loose aggregates by cryo-TEM (Dey et al. 2010), from which no diffraction was presented. These observations are consistent with the description of the matrix granules as genuinely amorphous deposits. As discussed above, the only hint of crystallinity in the granules corresponded to characteristic spacings of ice.

Finally, we return to the bacteriophage dataset. The T4 phage specimen was chosen for its well known structure and composition of DNA within a protein shell, plus protein tail, surrounded by amorphous ice. In order to characterize these materials individually, both the 0 tilt projection image and the reconstructed tomogram image from a central section were segmented manually using prior knowledge of the sample structure. The diffraction patterns from pixels of the same material were then averaged and analyzed together. The resulting averaged, radially binned diffraction patterns appear in Fig 8 on the left. Comparing the curves of the projection to the reconstruction, the most apparent difference is the shape of the curves of different materials. For the largest scattering vectors (i.e., diffraction angles) the curves stack as expected from gold (highest) to amorphous ice (lowest); DNA scatters more strongly than protein due to its higher density and elemental composition. In the projection, all materials - including the gold - show diffraction peaks of short-range order characteristic of amorphous ice (0.26*Å*^−1^ (Dubochet et al. 1982), 0.42*Å*^−1^ (Chapman and Somasundaram 2010)). Even in a pixel where another material is visible, the beam passes mostly through amorphous ice and thus the diffraction displays its characteristic features. In the reconstruction, only the ice shows both those peaks; the curves of the other materials show different structures. In other words, the reconstruction restricts to a specific section of the sample and effectively removes the ice peaks from voxels dominated by other materials. This once again demonstrates our ability to acquire and interpret depth-resolved diffraction patterns.

**Figure 8.**
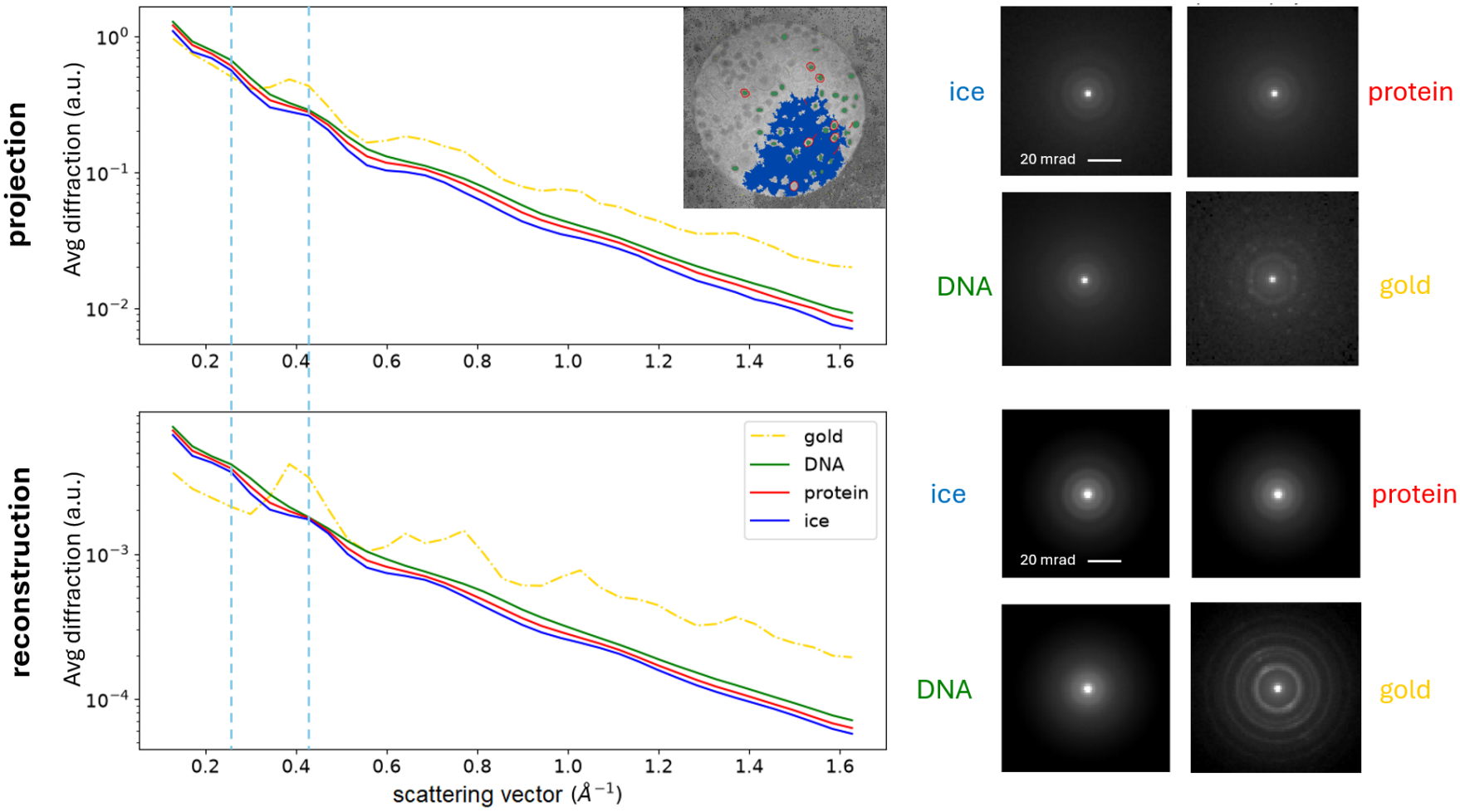
Diffraction analysis of vitreous ice, protein, DNA, and gold nanoparticles, comparing data from the 0 tilt projection (top) and the tomo4D reconstruction (bottom). The BF image was manually segmented and classified using prior knowledge of the sample (example in inlay), and the diffraction of the different materials was extracted accordingly and averaged. Averaged 2D diffraction patterns appear on the right, while the corresponding radial profiles are plotted on the left, with light blue dashed line marking the expected peaks for amorphous ice.

## Summary

The approach of tomo4D-STEM reconstruction offers a new measurement modality that should find broad application. Tomography has already been combined with phase contrast methods such as ptychography (Pelz et al. 2023) and shadow montage imaging (Seifer, Houben, and Elbaum 2026). A recent study combines real-space object tracking with tilt tomography by scanning nanobeam diffraction to facilitate parallel acquisition of 3DED data (Gholam et al. 2026). Tomo4D provides a route to reconstruct the entire 2D diffraction plane in a 5D hypercube. The reconstruction is a sum of diffracted intensities originating from a given voxel, plane, or sub-volume, akin to a spatially resolved contribution to a powder pattern. Material-based identification of crystalline nanoparticles suggests their use in life science cryo-tomography as versatile molecular labels for multiple targets, for example (Young et al. 2026). With the crystal domains identified, reprojection of the tilt series should enable, for example, orientation studies in thick specimens. Amorphous materials also provide a fingerprint in the differential scattering cross-section; both short-range order and incoherent atomic scattering signals are reconstructed. With adoption of machine learning methods it may be possible to make subtle distinctions on the basis of their localized diffraction, complementing approaches based on spectroscopy (Pfeil-Gardiner et al. 2024,Wolf, Houben, and Elbaum 2014). One important caveat is that the 4D phase space is limited; enhancement of spatial resolution by increasing the illumination convergence comes at the expense of diffraction resolution. Here we were able to acquire interleaved datasets with differing projector magnifications so as to cover complementary ranges of diffraction angles. This allows for localization of the diffraction within a volume reconstructed at higher spatial resolution. Future work will explore optimization of such parameters to the broad variety of potential applications.

## Acknowledgments

The authors are grateful to Shahar Seifer and Lothar Houben for their valuable input in conceptualization and analysis. They, and additionally Paul Klar provided valuable comments on the manuscript draft. Arina Dalaloyan assisted with cell sample preparation and Peter Kirchweger in data collection. Additional thanks go to Daniel Khaykelson and Lev Melnikovksi for advice on interpretation. The CdSe nanoparticles were a kind gift from the lab of Gilad Haran. Computational work was carried out on the Faculty of Chemistry’s high-performance computing facility CHEMFARM at the Weizmann Institute of Science, which is supported in part by the Ben May Center for Chemical Theory and Computation. This work was supported in part with funding from the European Union (ERC-Adv CryoSTEM, 101055413; Views and opinions expressed are however those of the authors only and do not necessarily reflect those of the European Union or the European Research Council. Neither the European Union nor the granting authority can be held responsible for them.), by the MBZUAI-WIS Joint Program for Artificial Intelligence Research and by Spanish MICIU/AEI/10.13039/501100011033 and ERDF, EU (grant PID2022-139071NB-I00).

ME is incumbent of the Sam and Ayala Zacks Professorial Chair in Chemistry. This research is made possible in part by the historical generosity of the Harold Perlman family.

## Notes

### Competing Interest Statement

The authors have declared no competing interest.

