## Supplementary Figures for "Tomo4D: depth-resolved 4D-STEM by tomographic reconstruction"

### Tomo4D: 4D-STEM tomographic reconstruction
### – Supplementary Information –


Shai Kiriati, Jose-Jesus Fernandez, Michael Elbaum


December 11, 2026

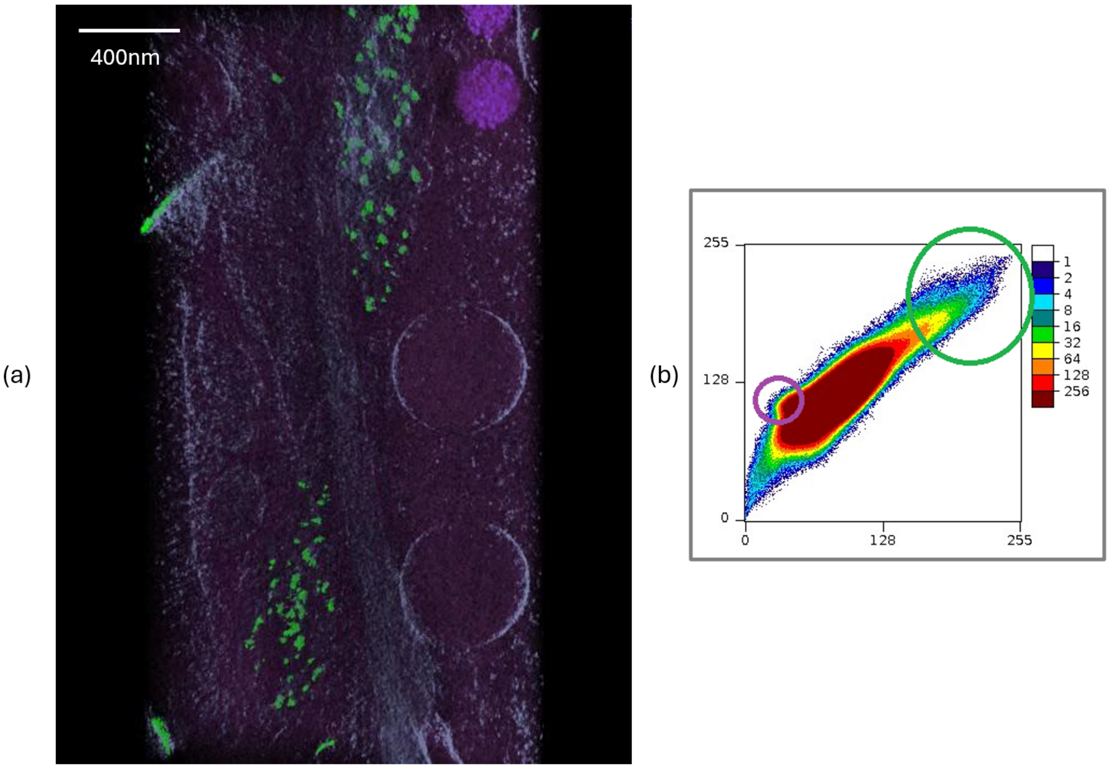


**Figure S1** – Segmentation of a cell with a prominently centered mitochondrion containing calcium phosphate matrix granules and lipid droplets in the same field of view. The segmentation relies on intensity pairs, ADF (20-100 mrad) vs inverted contrast BF (0-4 mrad), which identify the granules bright in both channels, whereas the lipid droplets appear bright in the inverted BF but dark in the ADF, actually darker than the surrounding aqueous cytoplasm. (b) A scatterplot (2D histogram) of the intensity pairs, ADF (20-100 mrad) vs inverted contrast BF (0-4 mrad), identifies the granules bright in both channels, whereas the lipid droplets appear bright in the inverted BF but dark in the ADF, actually darker than the surrounding aqueous cytoplasm. This inversion is a result of the higher Z number of the calcium phosphate in the granules. Extension to 3D provides a volume segmentation on the basis of chemical composition, with areas used for segmentation marked with circles in corresponding colors to (a)

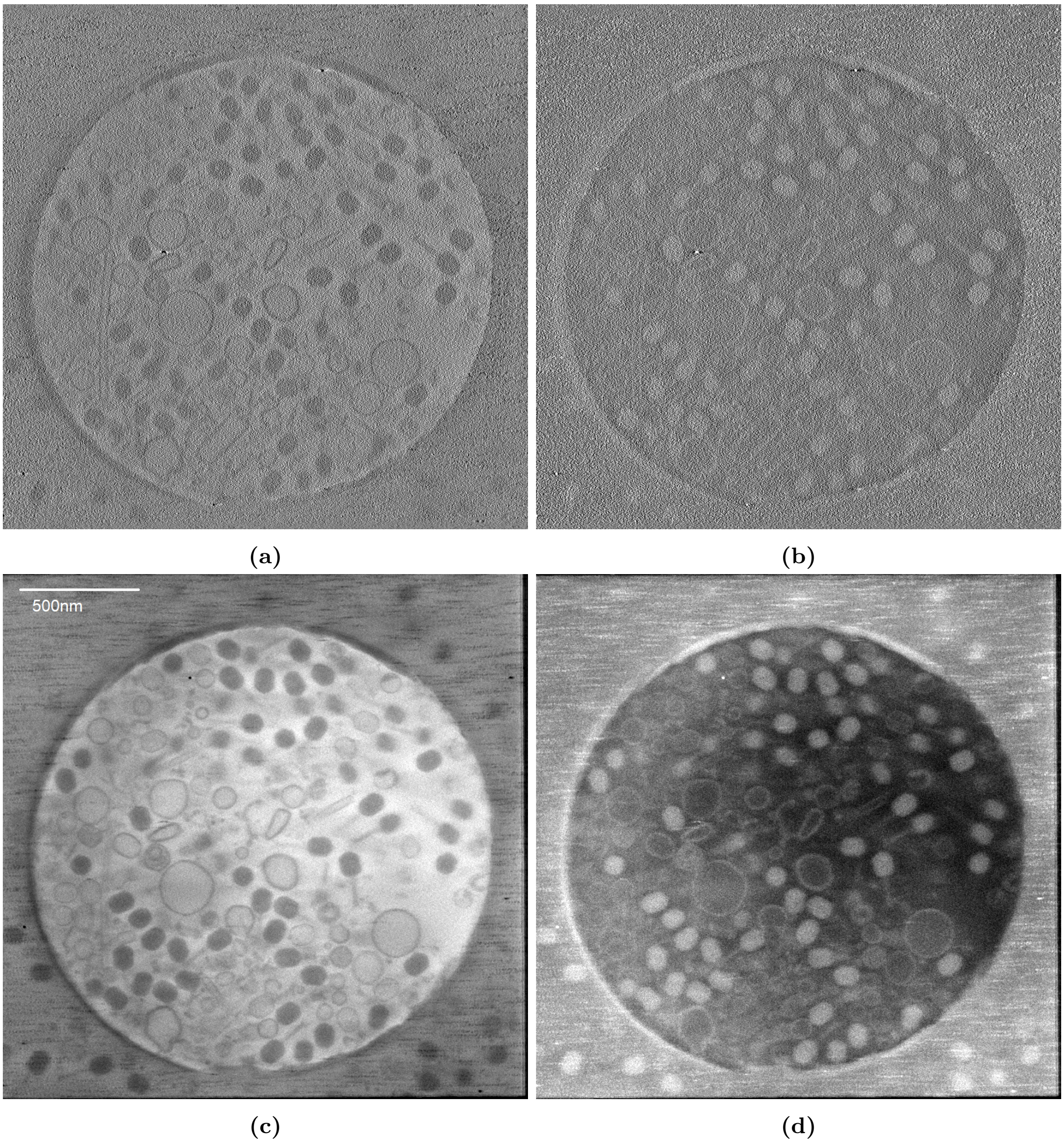


**Figure S2** – comparison of reconstructed tomogram middle slice of tomograms reconstructed from projection images, with the virtual detector applied to the measured data directly ((a), (b)), and a Tomo4D reconstructed slice with virtual detectors applied to the reconstructed 4D slice ((c), (d)). In (a) and (b) the virtual detectors were applied by an in-house Matlab code and the tomograms reconstructed with IMOD Etomo. In (c) and (d) the reconstruction was done using tomo4D, and virtual detectors applied with in-house code.

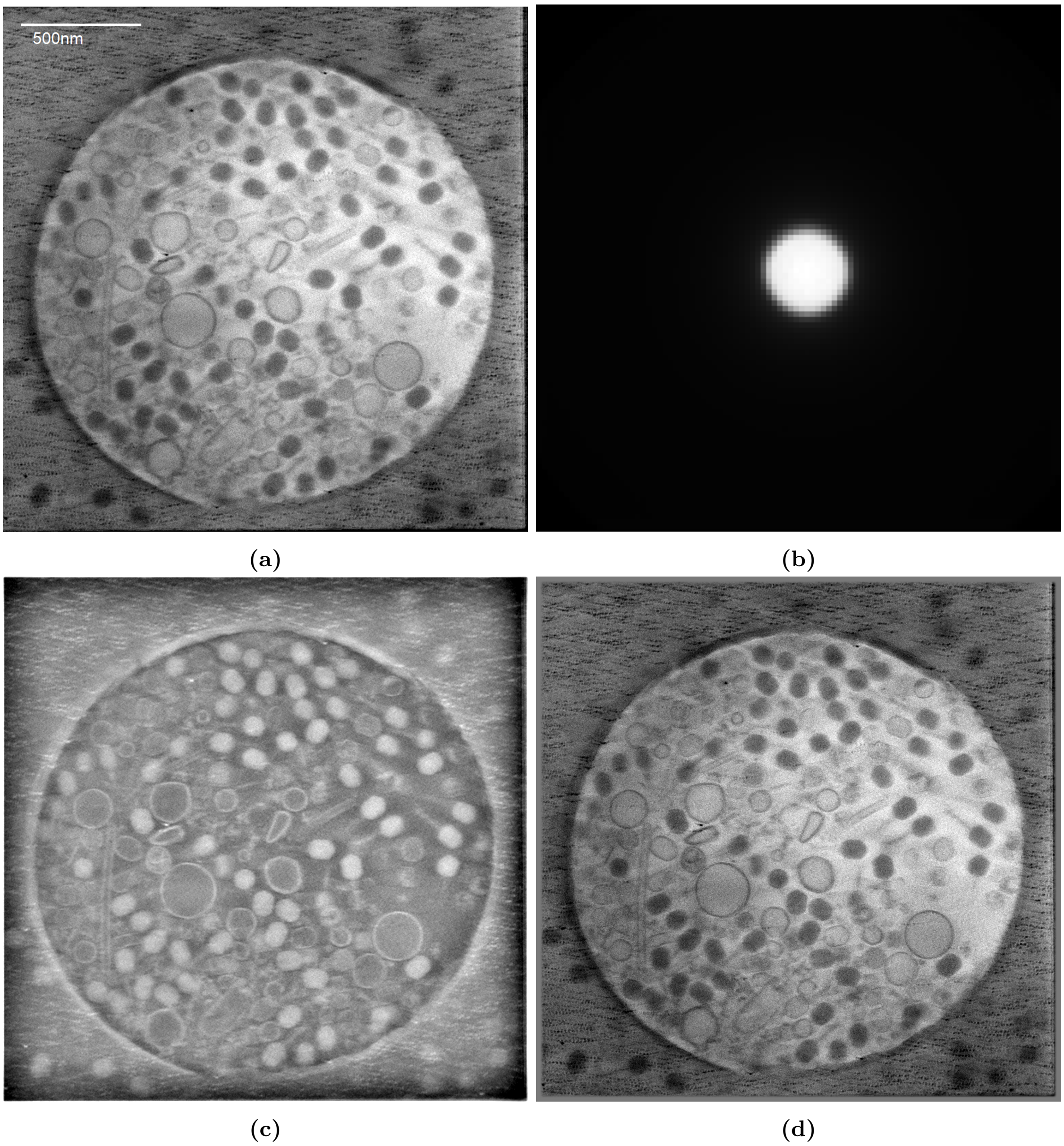


**Figure S3** – Demonstration of 4DSTEM image analysis methods applied to Tomo4D reconstructed dataset. (a) BF image of middle slice of tomo4D reconstructed tomogram from a dataset with large BF (b) Averaged diffraction over all of slice (convergence semiangle is 0.8mrad) (a) (c) piDPC image from the tomo4D reconstructed slice (d) Parallax/tcBF upsampled image of the tomo4D reconstructed slice. Since these methods apply to the bright field, we used a different camera length to acquire this data. Both datasets were acquired at the same tilt series, switching between camera lengths for a large BF dataset and a large scattering angle range dataset. Methods like $\pi$DPC (Kirchweger et al. 2025), that apply for simpler detectors (c), can be applied to the Tomo4D reconstructed dataset, as well as more complex methods like parallax correction/tcBF (d). In this case, since no defocus was applied in measurement, the processed images (c),(d) look much like the simple BF reconstruction (a). $\pi$DPC reconstruction was made with an inhouse code, parallax reconstruction was generated using py4DSTEM (Savitzky et al. 2021)

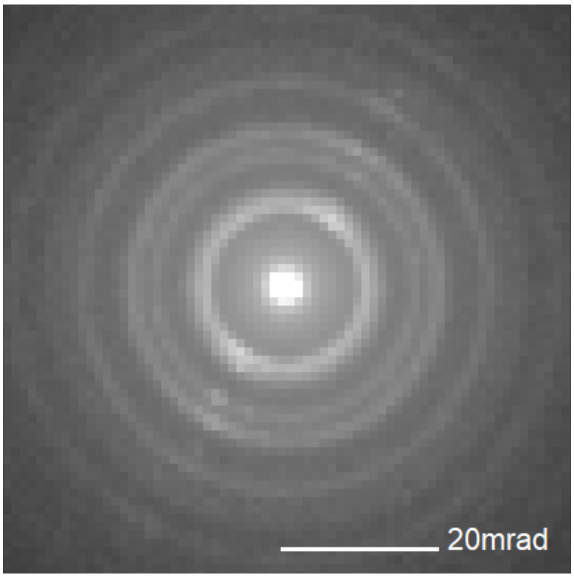


**Figure S4** – Averaged diffraction over many gold particles, showing a gold powder pattern. Also appears with different brightnes normalization in Fig 8

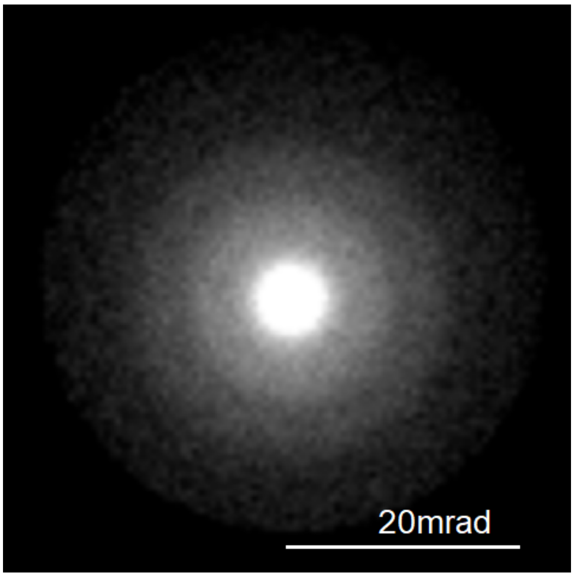


**Figure S5** – Diffraction pattern of a CdSe/ZnS QD inside a cell, summed over all projections. Since the crystalline diffraction is only visible from certain angles, and all projections include the amorphous diffraction of the cell and vitreous ice, the diffraction spots from the crystal are barely visible.

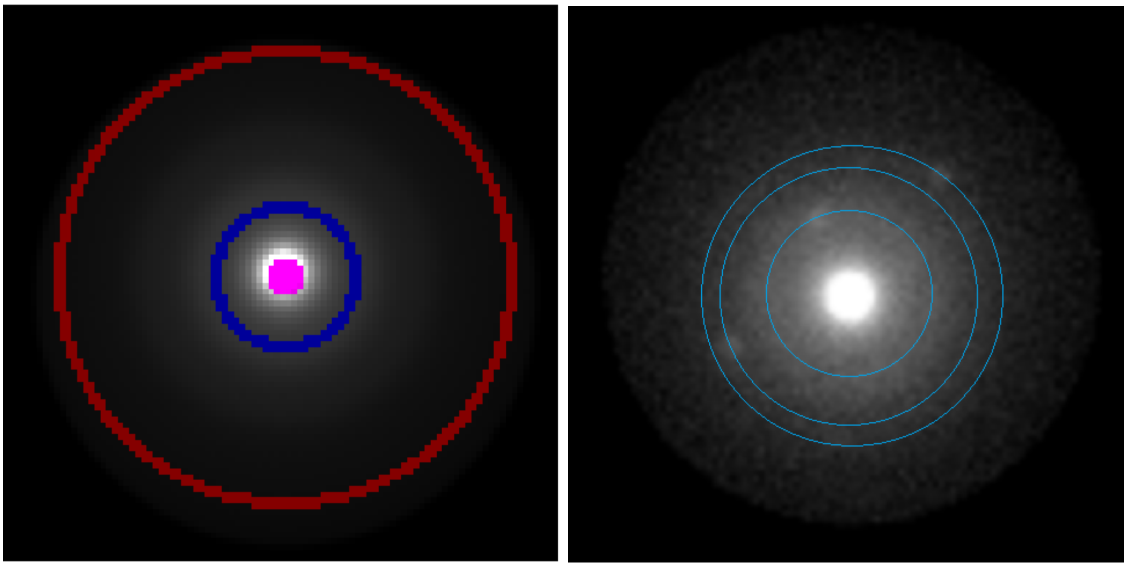

**(a)** **(b)**

**Figure S6** – (a) masks used for the segmentation in Supplementary Movie 6. Segmentation criteria were that ice should appear dark in magenta and red areas and bright in the blue area, while CdSe should appear dark in the magenta and blue areas and bright in the red area, where magenta represents the forward scattering or local bright field intensity. (b) Diffraction pattern summed over an area ($\sim$400 voxels) of ACP granules identified as ice by ring segmentation (see Supplementary Movie 6). Gamma correction was applied, and brightness adjusted so that the diffraction spots are visible, although weak. Ice rings marked in blue correspond to 102, 202 and 211 planes.

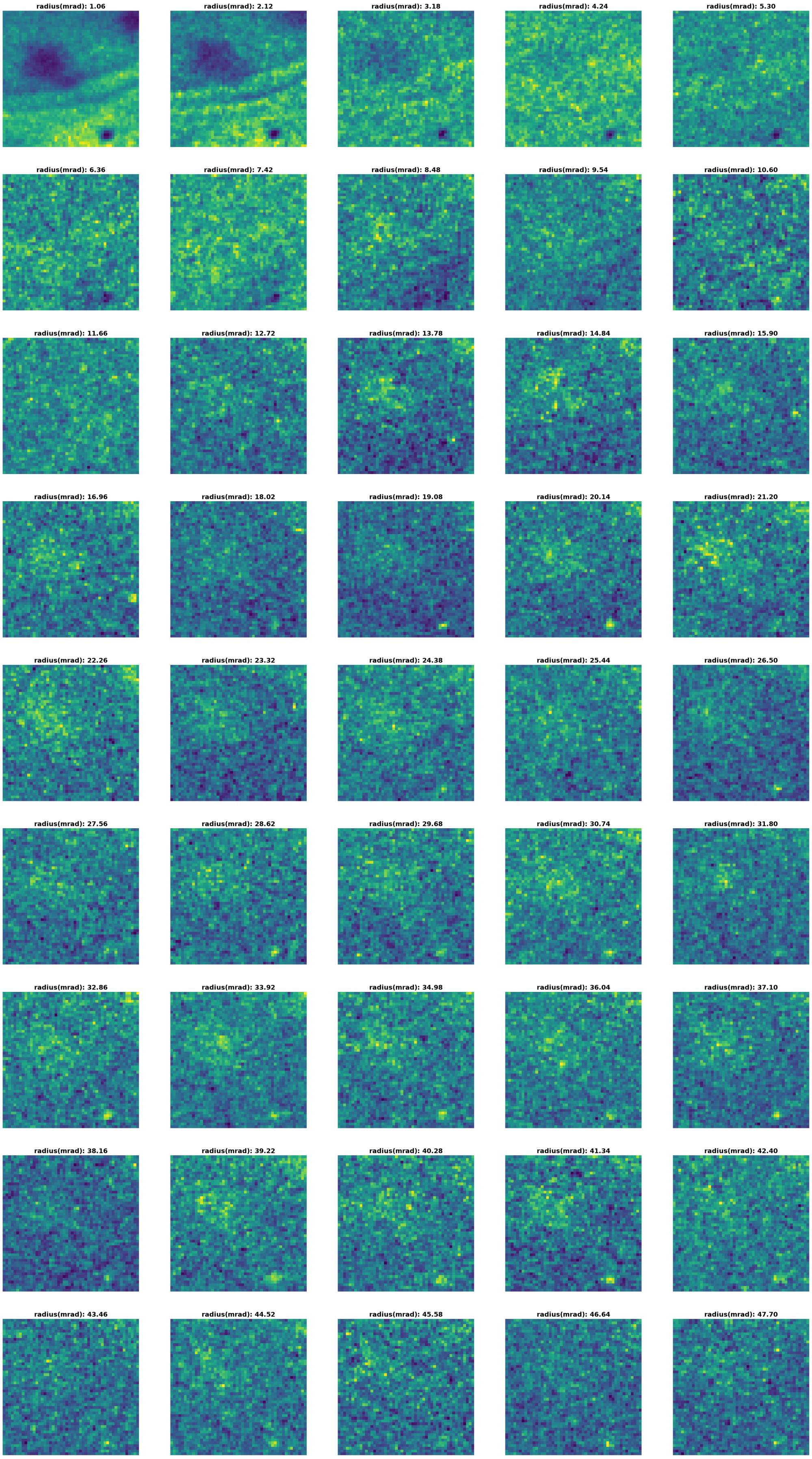


**Figure S7** – Normalized diffraction variance per radius for each location in the analyzed area of 7. Looking at the results for multiple different scattering angles, the crystalline gold clearly differs from the amorphous calcium phosphate.

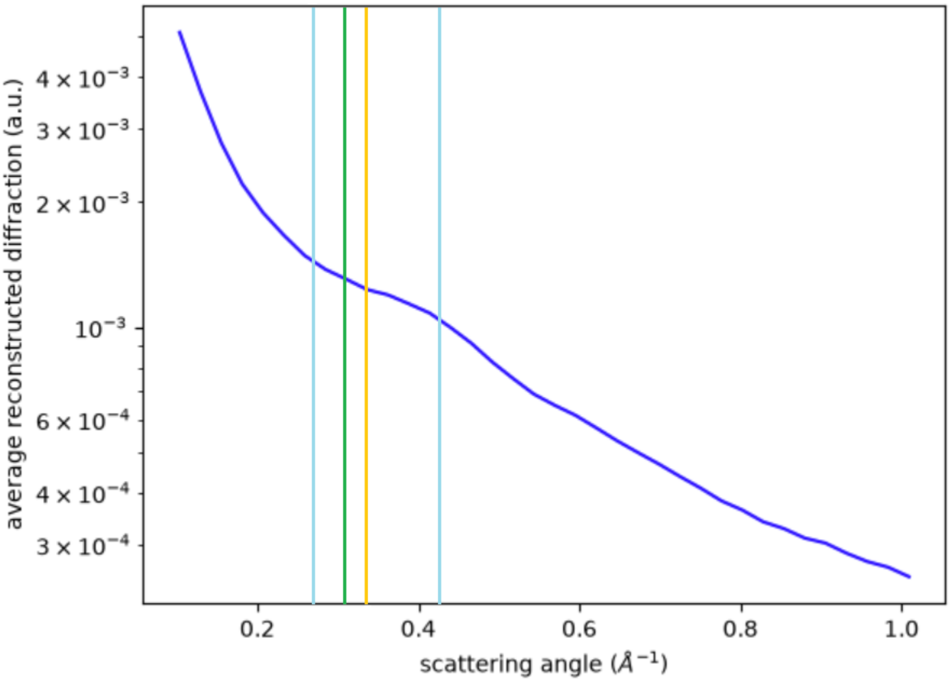


**Figure S8** – Radially binned reconstructed diffraction averaged over multiple ACP granules. For comparison, marked in light blue are amorphous ice peaks we found, in green and yellow biological and synthetic ACP peaks correspondingly according to (Mahamid et al. 2010)
